# AVN-944 combined with mindeudesivir attenuates human metapneumovirus infection in vitro

**DOI:** 10.64898/2026.12.08.772455

**Authors:** Erlend Ravlo, Jørn-Ove Schjølberg, Aleksandr Ianevski, Hilde Lysvand, Juho T. Väänänen, Toveann Ahlnäs, Anni I. Nieminen, Anne M. Mäkelä, Magnar Bjørås, Denis E. Kainov

## Abstract

Human metapneumovirus (hMPV) remains an important respiratory pathogen with limited virus-specific therapeutic options. We evaluated AVN-944 (AVN), an inhibitor of inosine monophosphate dehydrogenase, combined with the viral RNA-polymerase-directed antiviral mindeudesivir (MIN) in human retinal pigment epithelial (RPE) cells and retinal organoids (hROs). The single agents and the vidofludimus (VID)-MIN combination were included for comparison. AVN-MIN reduced hMPV infection in both models. Bliss excess was larger for AVN-MIN than for VID-MIN. Transfer of supernatants from AVN-MIN-treated RPE cultures was associated with lower hMPV infection in recipient cells. Adding MIN to AVN attenuated interferon-related and inflammatory transcriptional signatures. AVN-MIN was associated with changes in extracellular central-carbon metabolites. These findings support further evaluation of AVN-MIN against hMPV in preclinical and clinical studies.

## Introduction

Human metapneumovirus (hMPV) is an important cause of respiratory infections, particularly in young children, older adults, and immunocompromised individuals. Although hMPV primarily affects the respiratory tract, ocular involvement, including conjunctivitis, has also been reported [1].

Despite its clinical significance, treatment options remain limited. Drug repurposing offers an opportunity to identify antiviral candidates with existing pharmacological and clinical data [2-4]. However, antiviral monotherapy can lead to the emergence of drug-resistant variants. Combining compounds with different mechanisms of action may reduce this risk and improve antiviral efficacy, although their effectiveness, cytotoxicity, and potential drug interactions require experimental evaluation [5].

Combining host nucleotide-biosynthesis inhibitors with viral polymerase-directed antivirals may offer a treatment strategy against hMPV. Inhibitors of nucleotide biosynthesis restrict the supply of building blocks for viral RNA synthesis, whereas polymerase-directed antivirals interfere directly with viral RNA synthesis. AVN-944 (AVN) inhibits inosine monophosphate dehydrogenase (IMPDH), whereas vidofludimus (VID) inhibits dihydroorotate dehydrogenase (DHODH), targeting purine and pyrimidine biosynthesis, respectively [6-9]. Antiviral studies have explored nucleotide-metabolism inhibitors against several RNA viruses [10-14] and combinations with complementary targets against enteroviruses [15-19]. Mindeudesivir (MIN; VV116) is a nucleoside analogue whose active metabolite targets viral RNA-dependent RNA polymerase and has demonstrated antiviral activity against hMPV [20]. These findings provide a rationale for testing AVN-MIN, with VID-MIN as a comparison targeting pyrimidine biosynthesis.

Here, we evaluated AVN-MIN against hMPV-GFP in RPE cells and hROs, using the single agents and VID-MIN as comparators. We measured GFP reporter expression and cell viability in both models and examined secondary infection after supernatant transfer between RPE cultures. Transcriptomic, cytokine-array and metabolomic analyses characterized the accompanying host responses. The findings support further study of AVN-MIN.

## Materials and methods

### Compounds, virus, cells and retinal organoids

The compound panel comprised the IMPDH inhibitor AVN-944 (AVN; HY-13560), the DHODH inhibitor vidofludimus (VID; HY-14908), the polymerase-directed nucleoside prodrugs mindeudesivir hydrobromide (MIN; VV116; HY-145119AS), obeldesivir (OBEL; HY-145994), and remdesivir (REMD; HY-104077), and the nucleoside antimetabolite 6-azauridine (AZAU; HY-131611) [21]. All compounds were obtained from MedChemExpress.

Human telomerase reverse transcriptase (hTERT)-immortalized retinal pigment epithelial cells (hTERT RPE-1; ATCC CRL-4000) [22] were maintained in DMEM/F12 supplemented with 10% fetal bovine serum, 100 U/mL penicillin, and 100 µg/mL streptomycin at 37 °C in 5% CO□. Recombinant human metapneumovirus NL/1/00 expressing green fluorescent protein (hMPV-GFP) was obtained from ViroNovative and Erasmus Medical Center (Rotterdam, the Netherlands). Viral stocks were propagated in Vero E6 cells using DMEM supplemented with penicillin-streptomycin, 0.2% bovine serum albumin, 2 mM L-glutamine, and 1 µg/mL TPCK-treated trypsin. Human A549 cells expressing ACE2 [37] were maintained in DMEM with 10% fetal bovine serum and penicillin-streptomycin at 37 °C in 5% CO□. Recombinant SARS-CoV-2/Wuhan expressing mCherry (SARS-CoV-2-mCherry) was provided by Andres Merits and propagated in Vero E6 cells as described [38].

Human induced pluripotent stem cells (iPSCs) were generated from dermal fibroblasts using the CytoTune-iPS 2.0 Sendai Reprogramming Kit (Thermo Fisher Scientific; A16517). The iPSCs were maintained in Essential 8 medium (Thermo Fisher Scientific; A1517001) and passaged every 4-5 days using 0.5 mM EDTA (Thermo Fisher Scientific; 15575020). Retinal organoids were generated using the previously established laboratory protocol; details of differentiation and maturation are described in the cited laboratory protocol.

### Treatment, infection, imaging and viability

Approximately 4 × 10□ RPE cells were seeded per well in 96-well plates and cultured for 24 h in complete medium. The medium was then replaced with infection medium containing 0.2% bovine serum albumin (BSA), penicillin-streptomycin, and the indicated compounds. Eight concentrations ranging from 0.01 to 20 µM were tested using approximately threefold serial dilutions. Untreated control wells received no compounds. After 15 min of compound exposure, cells were infected with hMPV-GFP at a multiplicity of infection (MOI) of 0.01 or mock-infected. GFP fluorescence and corresponding bright-field images were acquired at 48 or 72 h post-infection (hpi) using an EVOS FL Auto 1 Cell Imaging System (Thermo Fisher Scientific). Cell viability was assessed using CellTiter-Glo (CTG; Promega), with luminescence measured on a FLUOstar Omega plate reader (BMG Labtech). Experiments were repeated independently, with three replicate wells per condition. For the SARS-CoV-2-mCherry experiment, A549-ACE2 cells were seeded at approximately 4 × 10□ cells per well, exposed to AVN or VID (0, 0.003, 0.008, 0.025, 0.074, 0.222, 0.667 or 2 µM), with or without MIN (1 µM), and mock-infected or exposed to SARS-CoV-2-mCherry at MOI 0.01. Following 15 min compound pre-exposure, cultures were maintained for 72 h. Representative fluorescence and bright-field images were acquired with the EVOS system, and viability was measured using CellTiter-Glo and the FLUOstar Omega reader, as above.

Exploratory GFP-response midpoints (EC□□) were estimated from representative image-derived fluorescence, while CC□□ values were estimated from mock-infected viability measurements. The apparent selectivity index was calculated as SI = CC□□/EC□□.

For combination assays, RPE cells were treated with different concentrations of AVN or VID in combination with MIN and infected with hMPV-GFP (MOI 0.01) or mock-infected. GFP fluorescence was assessed by microscopy, and cell viability was measured using CellTiter-Glo at 72 hpi. Exploratory Bliss analysis was performed using GFP intensities extracted from representative images and normalized to untreated infected controls. Expected combined inhibition was calculated as Bliss = A + B − A × B, where A and B represent the fractional inhibition by individual compounds. Bliss excess was calculated as observed minus expected inhibition and averaged across the 25 non-zero drug combinations.

For secondary infection assays, primary RPE cultures were designated P1 and recipient cultures P2. A 1 µL aliquot of supernatant from compound-treated, hMPV-GFP-infected P1 cultures was transferred to P2 cultures containing 100 µL of medium. No additional compounds were added to P2 cultures. GFP expression in P2 cells was used to assess the ability of transferred material to initiate infection.

Human retinal organoids were exposed to hMPV-GFP and treated with AVN (0.2 µM), VID (2 µM), MIN (1 µM), AVN-MIN, or VID-MIN. GFP fluorescence and corresponding bright-field images were acquired at 96 hpi, and organoid viability was assessed using CellTiter-Glo.

### 3^′^ RNA sequencing and transcriptomic analysis

Bulk 3′ RNA sequencing was performed on RPE cells at 48 hpi and hROs at 72 hpi. Both models included six treatment conditions (no drug, AVN, VID, MIN, AVN-MIN, and VID-MIN) in the presence or absence of hMPV infection, with three biological replicates initially available per condition. Sequencing was performed at FIMM Genomics, University of Helsinki, using an Element Biosciences AVITI platform with Cloudbreak FS chemistry and paired-end 2 × 75-bp reads. RNA quality control, library preparation, and generation of gene-level count matrices were performed by the sequencing facility.

For RPE transcriptomic analysis, one low-depth infected untreated sample (A8) was excluded, leaving 35 samples. Genes were filtered by expression, retaining 11,329 genes. Library sizes were normalized using trimmed mean of M-values (TMM), followed by voom-like precision weighting and empirical-Bayes moderated t-tests [23-25]. Differential expression was assessed relative to the corresponding untreated controls within each infection condition. P values were adjusted using the Benjamini-Hochberg method, and genes with FDR < 0.05 and |log_2_FC| ≥ 1 were considered differentially expressed. Preranked gene set enrichment analysis (GSEA) was performed using signed moderated t-statistics and 49 eligible MSigDB Hallmark gene sets (2025.1.Hs), with 10,000 size-matched random gene-set draws and correction for multiple testing [26-27].

For hRO transcriptomic analysis, two low-depth samples were excluded (one infected untreated and one uninfected AVN-MIN), leaving 34 samples. Gene counts were normalized using median-ratio size factors. Differential expression was assessed using empirical-Bayes moderated t-tests on normalized log_2_ counts per million, with Benjamini-Hochberg correction. A total of 12,985 expressed host genes were analyzed after excluding viral transcripts. Treatment effects were compared with untreated controls of the same infection status, using FDR < 0.05 and |log_2_FC| ≥ 1 to identify differentially expressed genes. Targeted preranked GSEA was performed using signed moderated t-statistics and 14 selected MSigDB Hallmark gene sets (2026.2.Hs), with 1,200 gene-label permutations and Benjamini-Hochberg correction across the selected sets [26-27].

### Human Cytokine Array

Human XL Cytokine Array membranes (R&D Systems; ARY022B; 105 analytes) were analyzed from processed 8-bit images. Each condition was represented by one membrane with duplicate technical spots. Background-corrected signals were averaged, and treatment-to-control ratios were calculated after quality filtering. Reference normalization was omitted from the primary analysis because 46 of 48 reference regions contained pixels at gray level 0. Stable differences required acceptable quality and a change of at least twofold in the same direction across all 30 analysis settings.

### Metabolomics profiling and metabolite-set enrichment analysis

Culture-medium metabolomics was performed at the Helsinki Metabolomics Center, University of Helsinki. Culture medium (90 µL) was extracted with 400 µL of cold acetonitrile:methanol:water (40:40:20), centrifuged, and processed using Phree phospholipid-removal plates. Extracts were dried under nitrogen, reconstituted in 40 µL of extraction solvent, and analyzed using a Vanquish UHPLC system coupled to a Q Exactive Orbitrap mass spectrometer (Thermo Fisher Scientific). Metabolites were separated on a SeQuant ZIC-pHILIC column and identified using accurate mass and retention-time matching against an in-house standard library. Pooled quality-control samples and blanks were included throughout the analysis.

The dataset comprised 36 samples representing six treatment conditions (no drug, AVN, VID, MIN, AVN-MIN, and VID-MIN), with or without hMPV infection, in biological triplicates. A total of 108 annotated metabolites were analyzed. Metabolite abundances were log_2_-transformed, and treatment-associated changes were calculated relative to the corresponding untreated controls. Statistical significance was assessed using two-sided Welch t-tests with Benjamini-Hochberg correction for multiple testing. Direct combination-versus-single-agent comparisons were also performed.

Metabolite-set enrichment analysis (MSEA) was performed using signed Welch t-statistics and 11 curated KEGG-associated metabolic pathways containing at least three measured metabolites. Enrichment significance was estimated using 10,000 random metabolite sets per pathway, followed by Benjamini-Hochberg correction. MSEA results were considered exploratory because of limited pathway coverage and potential metabolite correlations.

## Results

### Antiviral activity of AVN-MIN in RPE cells

We evaluated six nucleotide-targeting compounds against hMPV-GFP in RPE cells: AVN, VID, MIN, OBEL, REMD and AZAU (Figure 1A). All six compounds reduced GFP expression at higher concentrations (Figure 1B), with exploratory image-derived EC□ □ values of 0.029, 1.46, 0.443, 0.116, 0.021 and 0.426 µM, respectively. Cell viability measurements revealed concentration-dependent cytotoxicity for AVN and VID, with estimated CC□□ values of 12.76 and 6.54 µM, respectively (Figure 1C). MIN, OBEL, REMD and AZAU maintained more than 50% viability at the highest tested concentration (20 µM), indicating CC□□ > 20 µM. The corresponding apparent selectivity indices (SI = CC□□/EC□□) were approximately 435 for AVN, 4.47 for VID, >45 for MIN, >173 for OBEL, >942 for REMD and >47 for AZAU. AVN had a lower image-derived EC□□ and a higher apparent selectivity index than VID.

**Figure 1.**
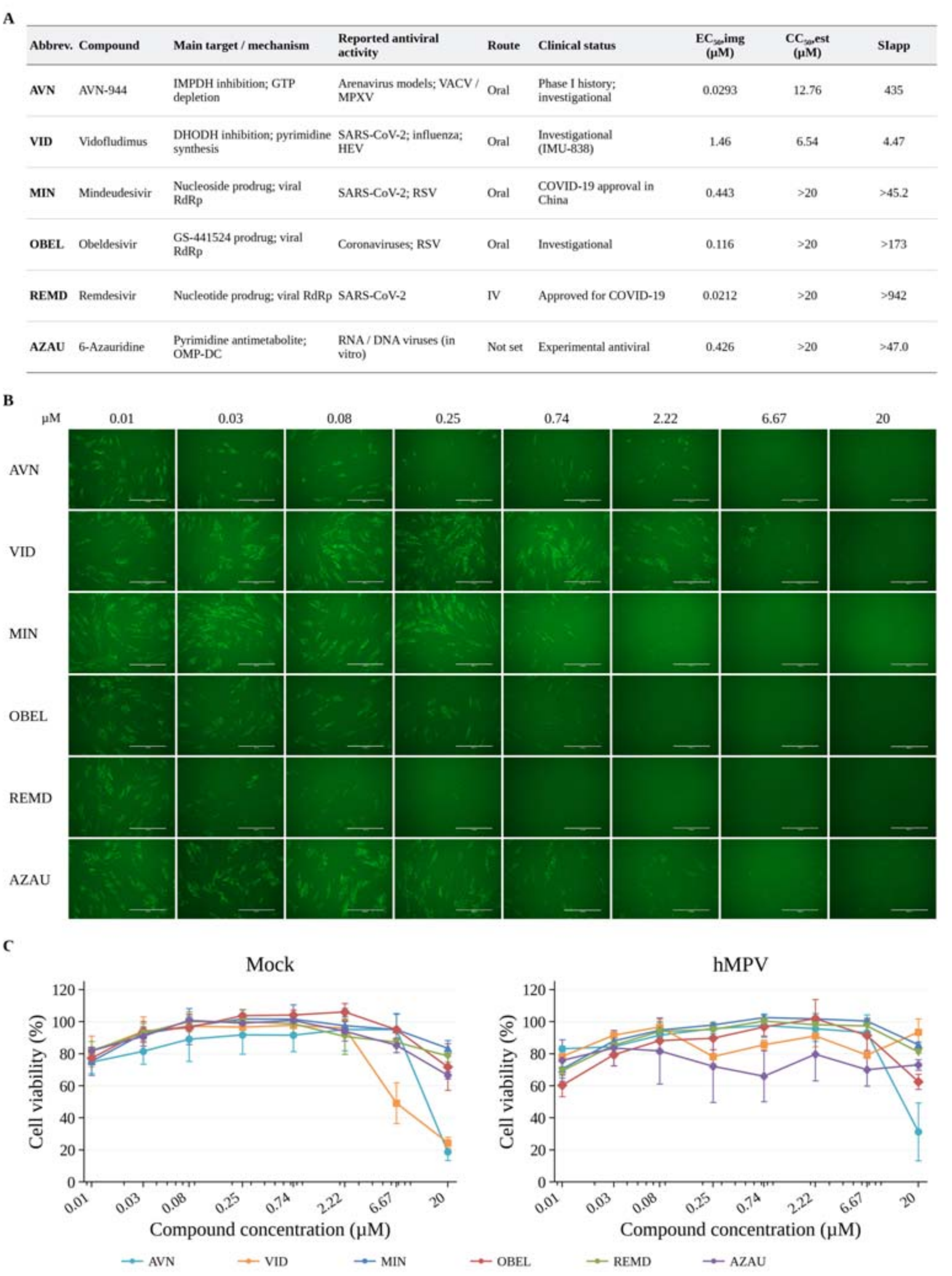
Single-agent antiviral activity and cytotoxicity of nucleotide-targeting compounds against hMPV-GFP. (A) Compound characteristics, reported antiviral activities, clinical status, and estimated EC□□, CC□□ and selectivity index (SI). (B) Representative GFP fluorescence images of hMPV-infected RPE cells treated with eight concentrations of each compound. Corresponding bright-field images are shown in Figure S1. (C) Cell viability in mock- and hMPV-infected RPE cells, expressed as mean ± SD.

AVN-MIN was evaluated alongside VID-MIN using 6 × 6 concentration matrices in hMPV-infected and mock-infected RPE cells. Both combinations reduced hMPV-GFP expression in a concentration-dependent manner (Figure 2A,B). Cell viability remained above 67% in wells containing nonzero concentrations of both drugs; mock-infected cells treated with 1 µM AVN alone had 56.54% viability (Figure 2C,D). Exploratory image-based Bliss analysis yielded mean excess scores of approximately +12.2 percentage points for AVN-MIN and +1.1 percentage points for VID-MIN. The larger image-derived Bliss excess for AVN-MIN supports further evaluation of this combination.

**Figure 2.**
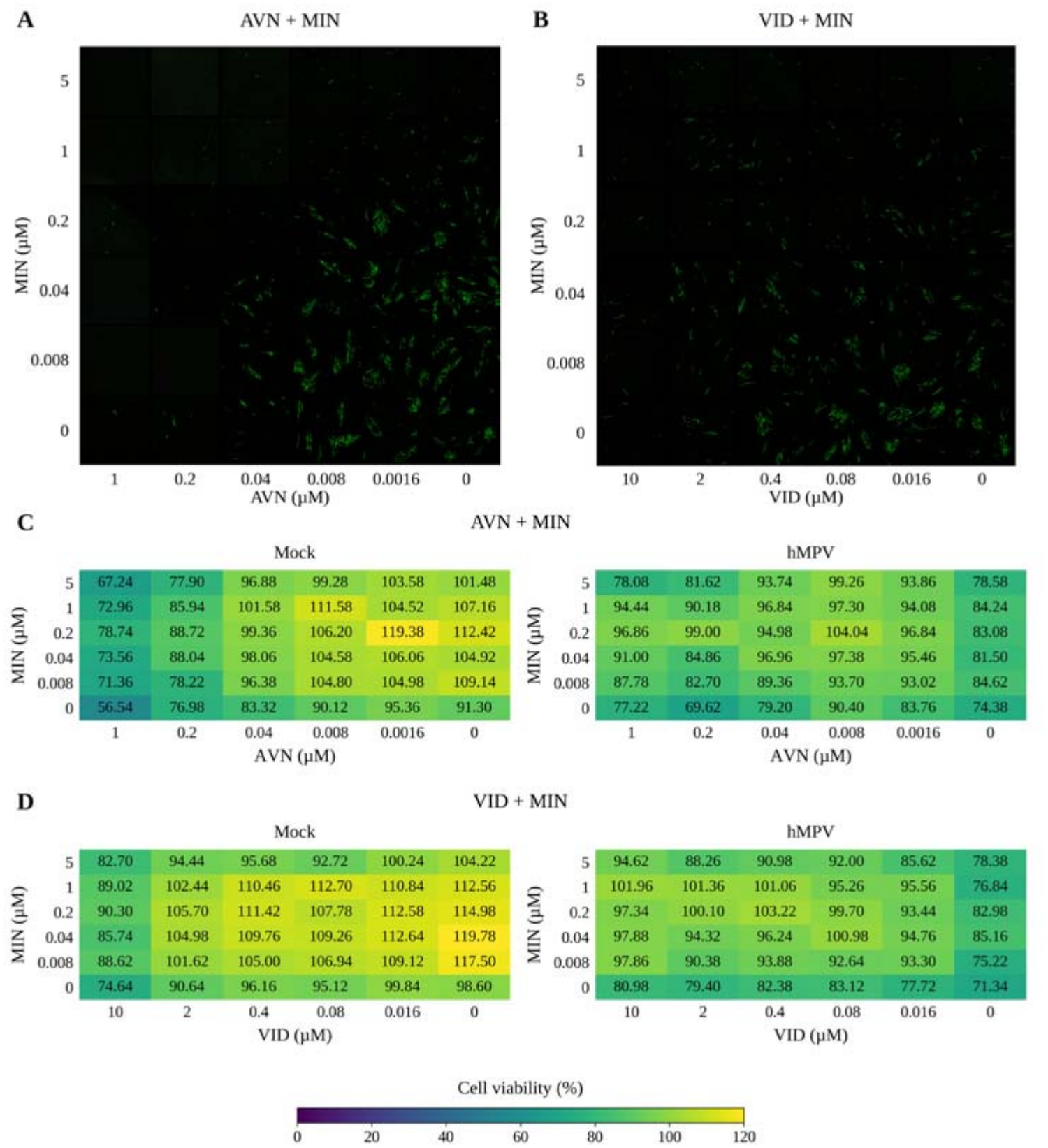
Antiviral activity and cell viability of AVN-MIN and VID-MIN combinations in RPE cells. (A, B) Representative hMPV-GFP fluorescence microscopy images of AVN-MIN (A) and VID-MIN (B) combinations across 6 × 6 concentration matrices at 72 hpi. (C, D) Corresponding cell viability in mock-infected (left) and hMPV-infected (right) RPE cells, expressed as percentages relative to the respective controls. Drug concentrations (µM) decrease from top to bottom for MIN and from left to right for AVN or VID. Zero-dose rows and columns represent single-agent and untreated controls. All viability heatmaps share a 0-120% scale.

To assess whether antiviral treatment reduced infection spread, supernatants from hMPV-infected primary RPE cultures (P1) were transferred to recipient cultures (P2) receiving no additional compounds (Figure 3A). GFP microscopy revealed reduced reporter expression in P2 cultures receiving material from AVN-MIN- and VID-MIN-treated cells, suggesting a reduced ability to initiate secondary infection. Cell viability remained relatively high in both P1 (78-99%) and P2 (79-93%) cultures across treatments (Figure 3B). The secondary-infection findings provide additional support for AVN-MIN activity, with a similar qualitative pattern observed for VID-MIN.

**Figure 3.**
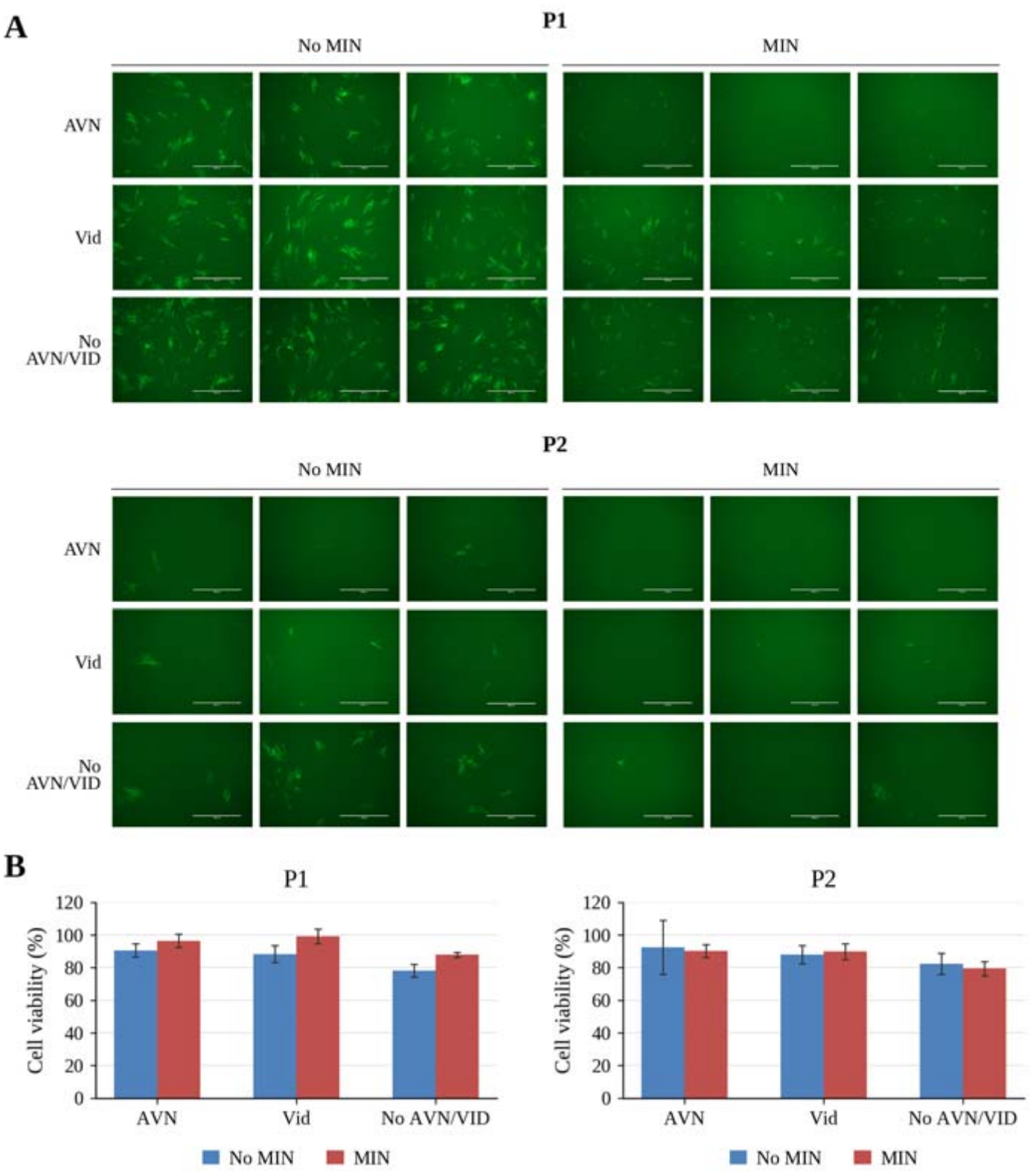
Effects of AVN-MIN and VID-MIN combinations on primary and secondary hMPV infection. (A) Representative GFP fluorescence images of primary (P1, upper) and secondary (P2, lower) RPE cultures. Rows represent AVN (0.2 µM), VID (2 µM), and no host-directed inhibitor, with or without MIN (1 µM). P2 cultures received supernatants from the corresponding P1 cultures without additional drug treatment. (B) Cell viability in P1 (left) and P2 (right), expressed as mean ± SD. Blue, without MIN; red, with MIN. AVN, AVN-944; VID, vidofludimus; MIN, mindeudesivir.

In the SARS-CoV-2-mCherry experiment, AVN-MIN increased the viability of infected A549-ACE2 cells at selected AVN concentrations, whereas VID-MIN showed no comparable improvement (Figure S2). The available fluorescence images suggested lower reporter expression with AVN-MIN, while the displayed VID-MIN panels showed no comparable reduction.

### Viral RNA and host responses to AVN-MIN in RPE cells

Transcriptomic and metabolomic analyses characterized the response to AVN-MIN alongside AVN, MIN, VID and VID-MIN in uninfected and hMPV-infected RPE cells (Figures 4 and 5). Cytokine-array imaging covered six infected conditions, comprising the untreated control and five treatment groups, as well as untreated and MIN-treated mock controls (Figure S3).

**Figure 4.**
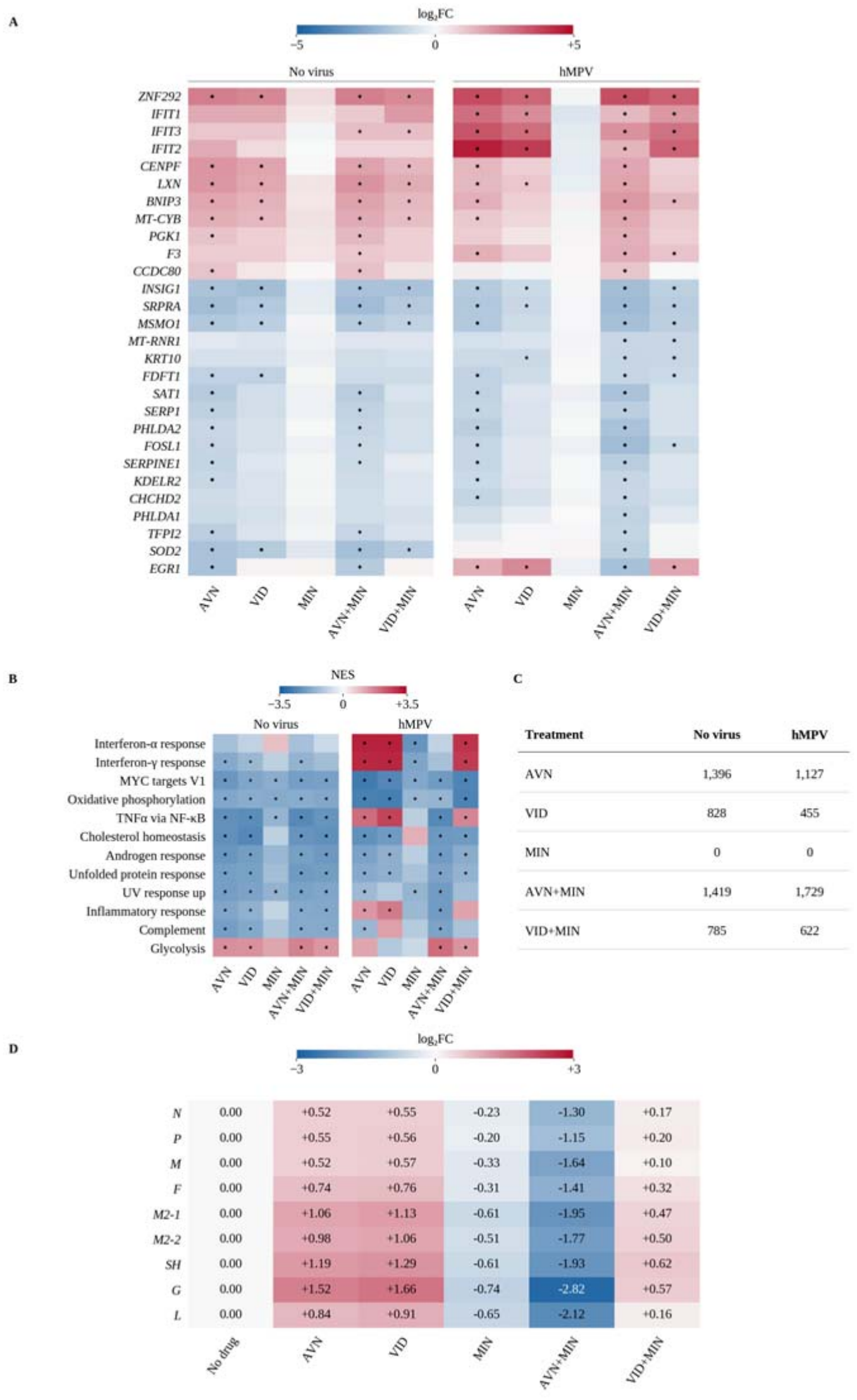
Host transcriptional responses and relative viral RNA signals in RPE cells. (A) Heatmap of log_2_ fold changes for 28 selected genes relative to infection-matched untreated controls. Dots indicate FDR < 0.05 and |log_2_FC| ≥ 1. (B) Preranked gene set enrichment analysis (GSEA) showing normalized enrichment scores (NES) for 12 selected MSigDB Hallmark pathways from 49 tested sets. Dots indicate FDR < 0.05 after correction across all tested pathways. (C) Numbers of differentially expressed genes for each treatment. (D) log_2_FC of nine hMPV-associated RNA features relative to infected untreated controls, normalized to nonviral assigned counts (n = 3).

**Figure 5.**
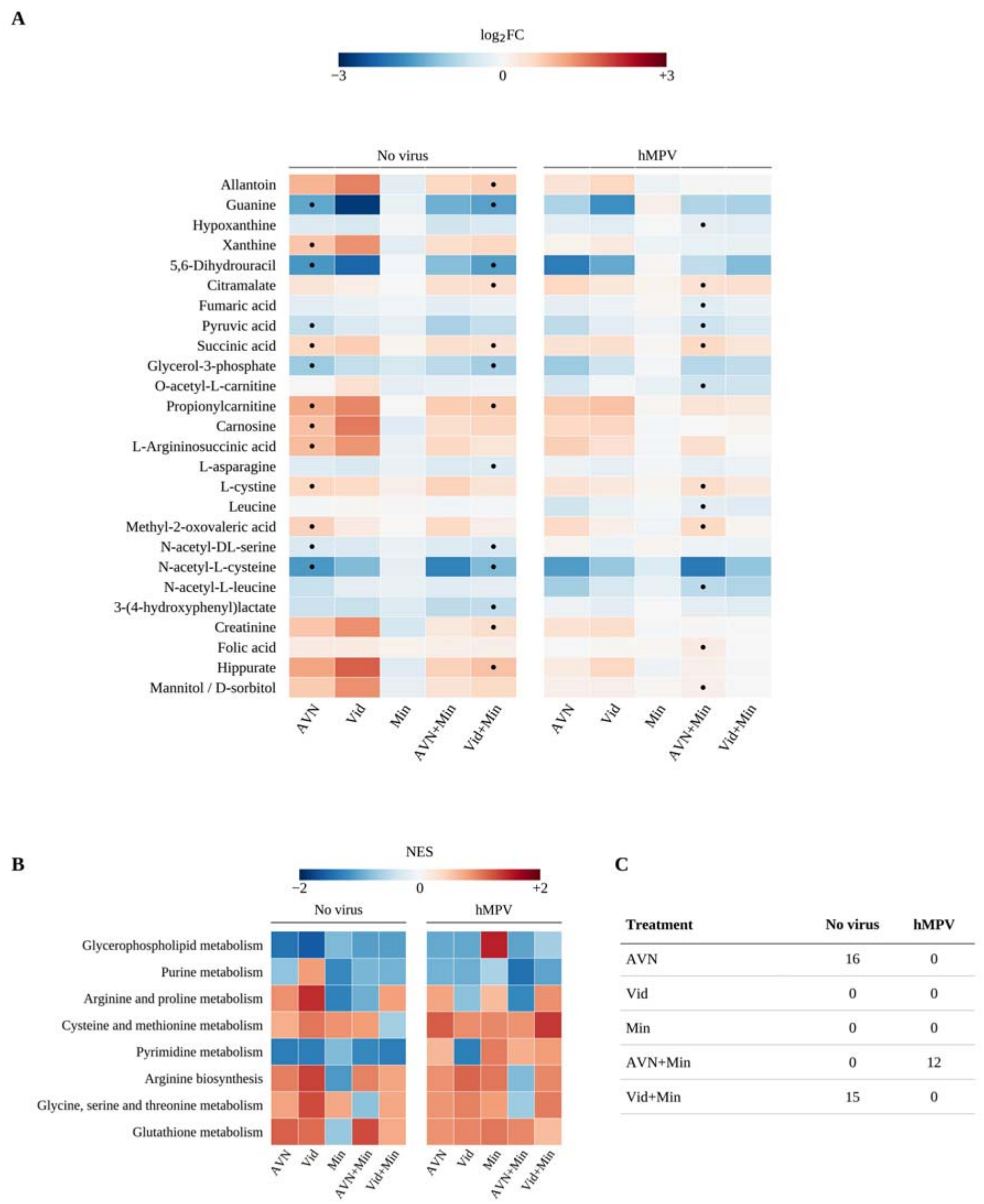
Metabolomic responses to AVN, VID, MIN, and their combinations in uninfected and hMPV-infected RPE cells. (A) Heatmap of log_2_ fold changes for 26 selected metabolites relative to infection-matched untreated controls. Dots indicate Benjamini-Hochberg FDR < 0.05. (B) Metabolite-set enrichment analysis (MSEA) showing normalized enrichment scores (NES) for eight selected KEGG-associated metabolic pathways. None reached FDR < 0.05. (C) Numbers of significantly altered metabolites for each treatment (FDR < 0.05). Three biological replicates were analyzed per condition (n = 3).

Transcriptomic analysis revealed substantial treatment-associated changes in RPE cells (Figure 4). Relative to infection-matched untreated controls, AVN-MIN altered 1,419 genes in uninfected cells and 1,729 genes in infected cells (FDR < 0.05, log_2_FC ≥ 1). The corresponding counts were 1,396 and 1,127 for AVN, 828 and 455 for VID, and 785 and 622 for VID-MIN, respectively. No genes met both thresholds following MIN treatment in either infection condition. In infected cells, AVN and VID increased expression of interferon-stimulated genes IFIT1, IFIT2 and IFIT3 and enriched interferon-α and interferon-γ responses (NES 3.02-3.16), alongside TNFα-NF-κB signaling and reduced oxidative phosphorylation (Figure 4A-C).

Adding MIN modified these responses, particularly for AVN-MIN, which altered 233 genes relative to AVN alone in infected cells, including reduced expression of IFIT2, NFKBIA, CXCL8, and CCL3. In contrast, VID-MIN altered only four genes relative to VID alone. AVN-MIN attenuated interferon and inflammatory signatures, whereas VID-MIN retained positive interferon-response enrichment relative to infected untreated controls. All nine hMPV RNA features, normalized to nonviral assigned counts, were lower with AVN-MIN (log_2_ ratios −2.82 to −1.15) and MIN alone (−0.74 to −0.20) relative to untreated infected controls. AVN, VID and VID-MIN showed positive log_2_ ratios (Figure 4D).

Cytokine-array analysis showed that angiogenin signals were approximately 63% lower with MIN and 59% lower with AVN and 37% higher with VID relative to untreated hMPV-infected controls. AVN-MIN reduced the MCP-1 signal by approximately 34%, while PDGF-AA remained largely unchanged. Angiogenin signals in both combination groups failed the quality criteria. Across all 105 analytes, no treatment-associated twofold difference consistently met the quality criteria across all 30 analysis settings (Figure S3).

Metabolomic profiling of 108 annotated metabolites identified AVN-MIN as the only treatment associated with FDR-significant metabolite changes in infected RPE cells: 12 metabolites were altered, including decreased pyruvate and fumarate and increased succinate (Figure 5A,C). In uninfected cells, AVN altered 16 metabolites, including decreased guanine and N-acetyl-L-cysteine, whereas VID-MIN altered 15 metabolites. Neither VID nor MIN alone produced FDR-significant changes. No metabolic pathway reached FDR significance in metabolite-set enrichment analysis (Figure 5B).

In infected RPE cells, AVN-MIN produced the largest decrease in normalized viral RNA features among the tested treatments, together with attenuation of selected interferon-related and inflammatory signatures relative to AVN alone and changes in extracellular metabolites. VID-MIN showed a different host-response profile and positive normalized viral RNA ratios relative to untreated infected controls.

### AVN-MIN reduces hMPV-GFP expression in retinal organoids

AVN-MIN was evaluated in human retinal organoids (hROs), with VID-MIN included as a comparator (Figure 6). At 96 h post-infection, AVN-MIN reduced hMPV-GFP fluorescence from 85 ± 28 to 24 ± 5 relative units (RU) compared with AVN alone, whereas VID-MIN reduced fluorescence from 43 ± 8 to 25 ± 19 RU compared with VID alone (Figure 6A-C). MIN alone did not reduce GFP fluorescence relative to untreated controls (100 ± 27 versus 100 ± 30 RU). Cell viability ranged from 78% to 101% across treatments (Figure 6D). Exploratory Bliss analysis yielded excess inhibition of 61 and 18 percentage points for AVN-MIN and VID-MIN, respectively, indicating greater-than-expected combined effects under the Bliss independence model. AVN-MIN showed a larger descriptive improvement over its corresponding single-agent response than VID-MIN, while the mean GFP endpoints for the two combinations were similar.

**Figure 6.**
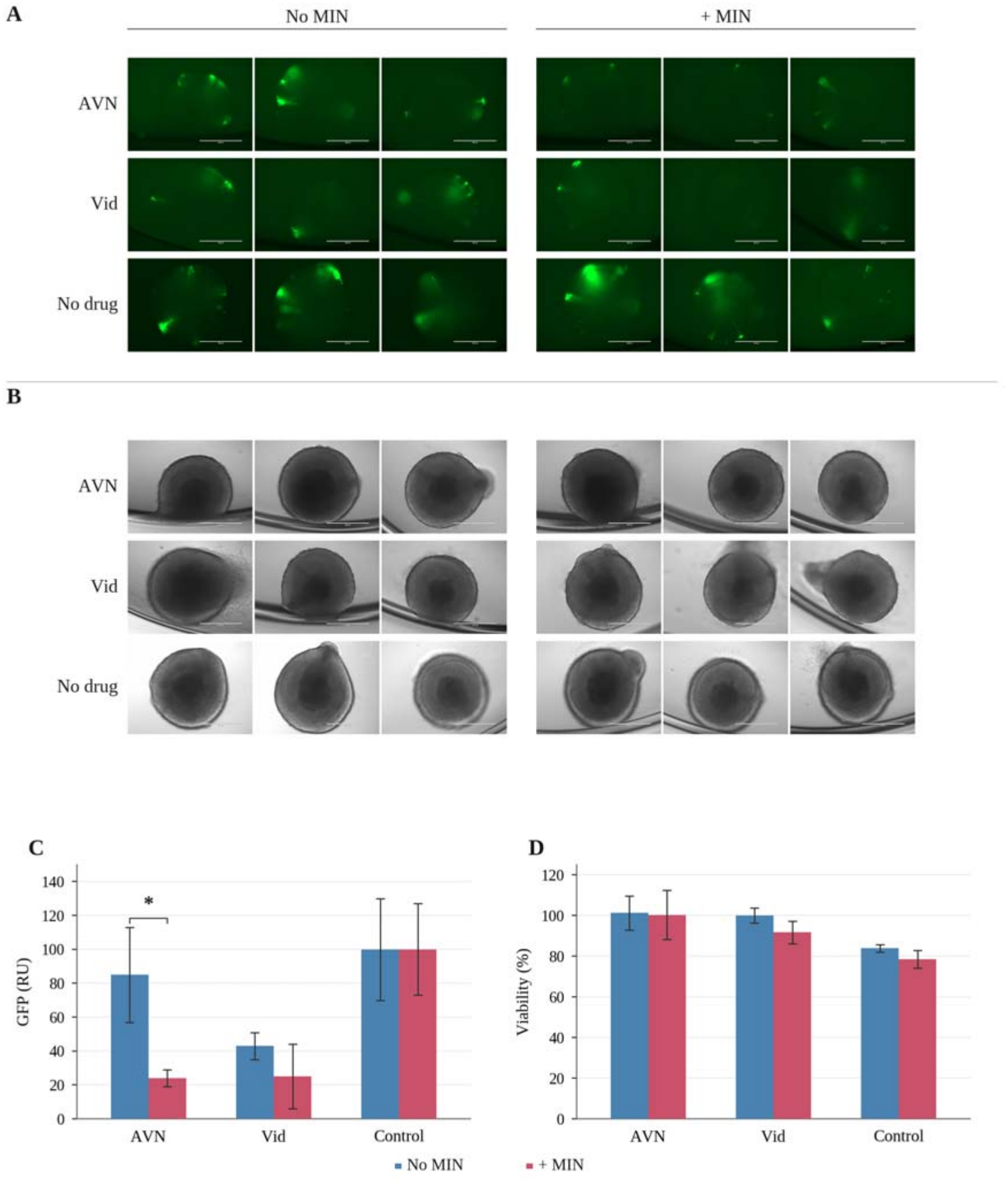
Effects of AVN-MIN and VID-MIN combinations on hMPV infection in human retinal organoids. (A, B) Representative GFP fluorescence (A) and corresponding bright-field (B) images at 96 h post-infection. Organoids were treated with AVN (0.2 µM), VID (2 µM), or neither compound, with or without MIN (1 µM). (C) GFP fluorescence (relative units, RU) and (D) cell viability (%), expressed as mean ± SD (n = 3). Blue, without MIN; red, with MIN. An exploratory unpaired Student t-test indicated reduced GFP fluorescence for AVN-MIN compared with AVN alone (P = 0.0206, unadjusted); this comparison was not significant with Welch’s test (P = 0.0595).

Transcriptomic profiling at 72 h post-infection identified 318 differentially expressed genes following AVN-MIN treatment in uninfected organoids and 47 in infected organoids, relative to infection-matched untreated controls (FDR < 0.05, |log_2_FC| ≥ 1; Figure 7A,C). AVN alone altered 263 and 54 genes, respectively. VID and VID-MIN altered 4 and 12 genes in uninfected organoids, respectively, and neither treatment yielded genes meeting both thresholds in infected organoids. MIN alone yielded no genes meeting both thresholds in uninfected organoids and one in infected organoids.

**Figure 7.**
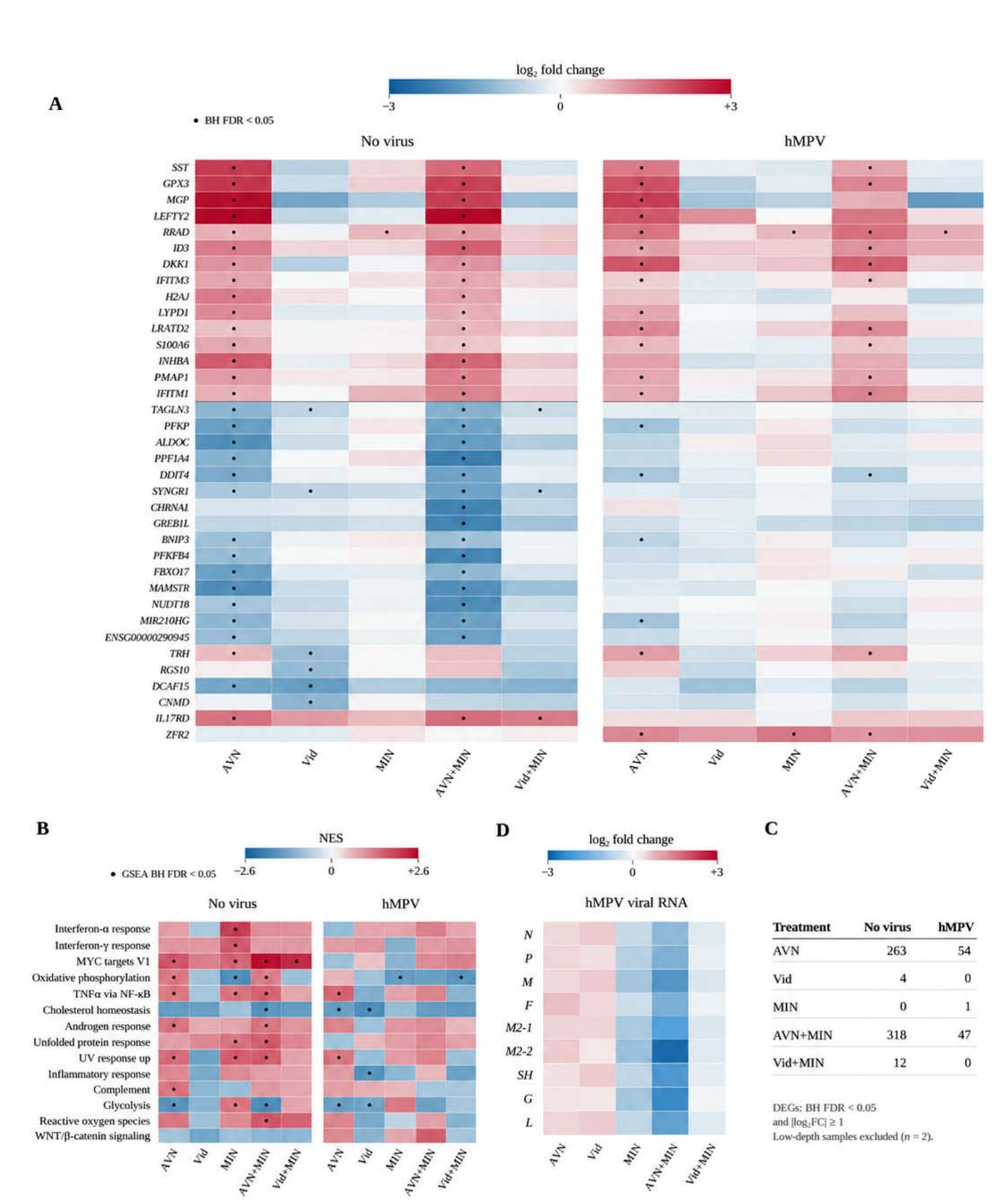
Host transcriptional responses to nucleotide-targeting treatments in human retinal organoids. (A) Heatmap of log_2_ fold changes for 36 selected host genes following AVN, VID, MIN, AVN-MIN, and VID-MIN treatment in uninfected and hMPV-infected organoids. Dots indicate FDR < 0.05. (B) Targeted preranked gene set enrichment analysis (GSEA) showing normalized enrichment scores (NES) for 14 selected MSigDB Hallmark pathways. Dots indicate FDR < 0.05 after correction across the tested pathways. (C) Numbers of differentially expressed genes (FDR < 0.05, |log_2_FC| ≥ 1). (D) Relative abundance of nine hMPV-associated RNA features, expressed as log_2_ fold changes compared with untreated infected controls and normalized to nonviral assigned counts.

Gene set enrichment analysis revealed treatment-specific responses (Figure 7B). In uninfected organoids, AVN-MIN increased MYC target enrichment (NES = 2.57) and reduced glycolysis enrichment (NES = −1.79), whereas MIN alone increased interferon-α and interferon-γ response signatures (NES = 2.07 and 1.80, respectively). In infected organoids, AVN increased TNFα-NF-κB signaling and reduced glycolysis enrichment, while VID reduced cholesterol-homeostasis and inflammatory-response signatures. No significant enrichment among the 14 selected pathways was detected following AVN-MIN treatment in infected organoids.

AVN-MIN reduced hMPV-GFP fluorescence in retinal organoids and was associated with lower normalized viral RNA features at 72 h post-infection (Figure 7D). Its host transcriptional response depended on infection status, with more gene-level changes in uninfected than infected organoids. VID-MIN also reduced reporter fluorescence but was associated with fewer genes meeting the differential-expression criteria.

Exploratory metabolomic profiling of hRO culture medium identified increased cytidine abundance with AVN-MIN in infected organoids after multiple-testing correction (Figure S4). AVN alone increased cytidine, thymidine and dCMP in both uninfected and infected organoids, whereas VID increased pyruvate in infected organoids. These findings describe treatment-associated changes in extracellular nucleotide-related and central-carbon metabolites.

## Discussion

This study identifies AVN-MIN as a candidate combination against hMPV in human cell and organoid cultures. AVN-MIN reduced hMPV-mediated GFP reporter expression and showed lower viral RNA signals in both models. Adding MIN to AVN produced a larger decrease in organoid GFP fluorescence than adding MIN to VID.

The RPE transcriptomic data showed how adding MIN changed the response to AVN. In infected cells, AVN and VID increased interferon-stimulated genes (IFIT1, IFIT2 and IFIT3) and enriched interferon and inflammatory pathways. Adding MIN to AVN reduced IFIT2, NFKBIA, CXCL8 and CCL3 expression relative to AVN alone and attenuated the corresponding pathway signatures. VID-MIN retained interferon-response enrichment relative to untreated infected controls. The cytokine-array analysis provided FURTHER evidence of treatment-associated changes in host-protein signals. The reduction in MCP-1 signal following AVN-MIN treatment was consistent with the attenuation of inflammatory transcriptional signatures. Metabolomics further distinguished AVN-MIN during hMPV infection. In infected RPE cells, it was the only treatment associated with FDR-significant changes in extracellular metabolites, including decreased pyruvate and fumarate and increased succinate. AVN alone altered 16 metabolites in uninfected RPE cells, including decreased guanine.

Retinal-organoid transcriptomics showed that the host response to AVN-MIN depended on infection status. AVN-MIN altered 318 genes in uninfected hROs and 47 in infected hROs, compared with 12 and zero following VID-MIN. AVN-MIN increased MYC target enrichment and reduced glycolysis enrichment in uninfected organoids; no significant enrichment among the 14 selected pathways was detected in infected organoids. MIN alone enriched interferon-α and interferon-γ pathways in uninfected organoids, where no individual genes met both the FDR and fold-change thresholds. The increase in extracellular cytidine with AVN-MIN in infected hROs provided an additional indication of altered nucleotide-related metabolism. AVN alone increased cytidine in both infection conditions, while VID increased pyruvate during infection. These findings complement the RPE results while emphasizing the dependence of the metabolic response on the experimental model.

Therapeutic virotyping provides a rationale for pairing AVN with MIN [28]. AVN targets host purine nucleotide biosynthesis (N1), whereas MIN targets viral RNA polymerization (N2). VID-MIN provides a comparison in which pyrimidine biosynthesis is targeted at N1 (Figure 8). Although both combinations fall within the N1 + N2 framework, their measured viral RNA and host responses differed. This comparison supports direct evaluation of the individual drug pairs and prioritizes AVN-MIN for further study under the tested conditions.

**Figure 8.**
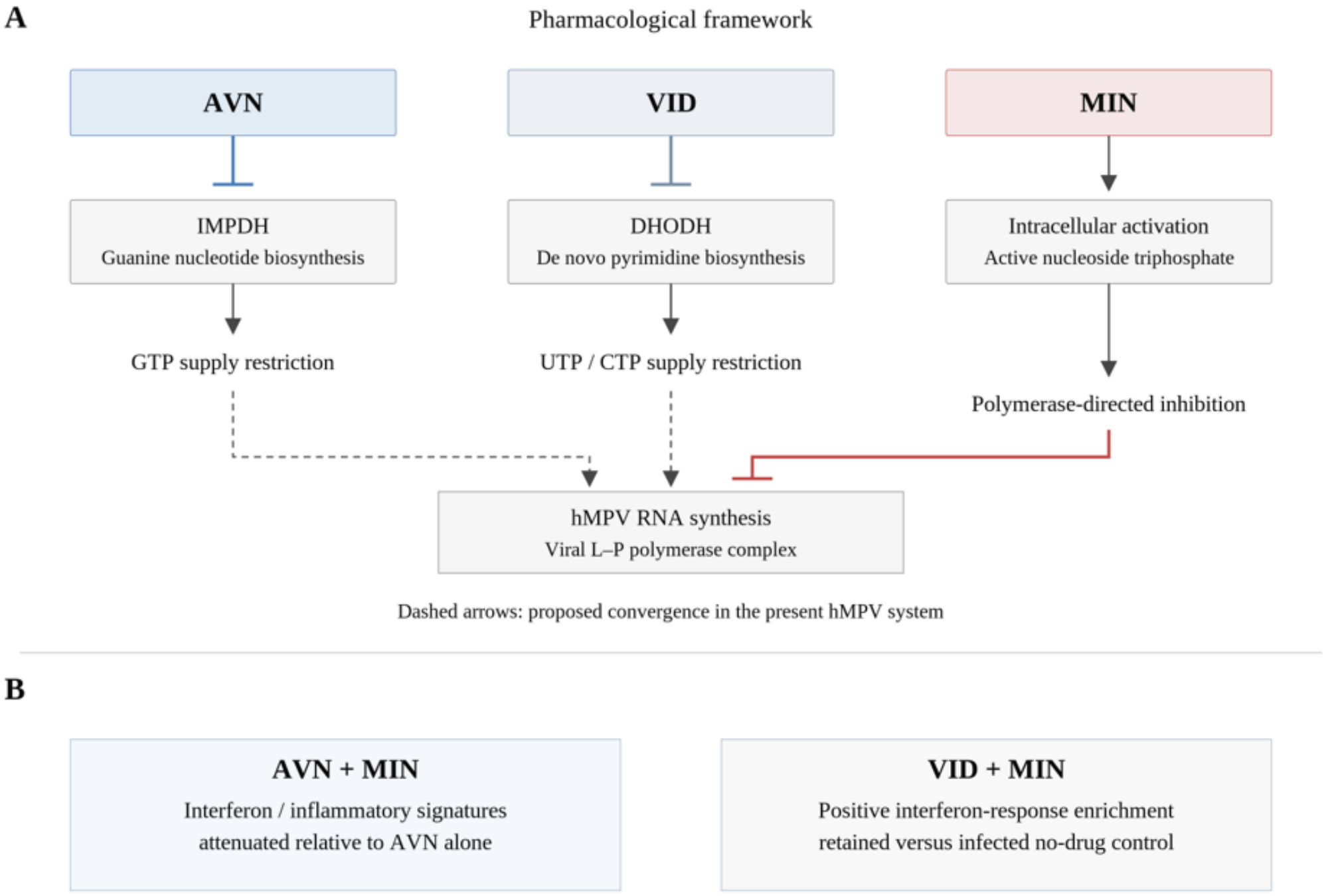
Therapeutic virotyping framework for AVN-MIN and the VID-MIN comparator against hMPV. (A) AVN inhibits IMPDH-dependent guanine nucleotide biosynthesis, whereas VID inhibits DHODH-dependent pyrimidine biosynthesis (N1). MIN targets viral RNA polymerization following intracellular activation (N2). Both combinations represent N1 + N2 interventions. Dashed arrows indicate proposed effects on nucleotide supply rather than experimentally confirmed depletion. (B) Distinct host responses in hMPV-infected RPE cells. AVN–MIN attenuated interferon and inflammatory signatures relative to AVN alone, whereas VID–MIN retained interferon-response enrichment relative to untreated infected controls.

The potential relevance of this combination strategy to other viruses warrants investigation. Previous studies have reported antiviral activity of AVN against vaccinia and monkeypox viruses [29], VID against several RNA and DNA viruses [30], and MIN against SARS-CoV-2, respiratory syncytial virus, and enteroviruses [17,31-32]. Moreover, AVN has undergone phase I clinical evaluation, vidofludimus calcium has been investigated in phase I and II studies, and MIN has been evaluated clinically for COVID-19 [8,33-36]. These data provide pharmacological and clinical context for further development, although they do not establish the safety or efficacy of the proposed combinations. Oral MIN has already demonstrated antiviral activity against hMPV in mice, reducing viral RNA loads and improving lung pathology [20]. This provides a preclinical basis for evaluating AVN-MIN against MIN monotherapy.

Previous SARS-CoV-2 studies reported enhanced antiviral activity when DHODH inhibitors were paired with remdesivir or molnupiravir [30,39,40], although AVN-944 showed little interaction with these nucleoside analogues in one Calu-3 study [39]. In our SARS-CoV-2-mCherry experiment, AVN-MIN increased infected-cell viability at selected concentrations, whereas VID-MIN showed no comparable improvement (Figure S2). This difference may reflect compound-, dose- or model-specific effects.

Several limitations should be acknowledged. GFP fluorescence and image-derived Bliss estimates provide preliminary measures of antiviral activity and require validation using quantitative fluorescence measurements, infectious-virus titration, and replicate-based dose-response analyses. The P1-P2 transfer assay supports reduced secondary infection but cannot exclude residual drug carryover. Furthermore, RPE cells and retinal organoids provide useful human experimental models but do not reproduce the respiratory environment in which hMPV primarily causes disease. Future studies should evaluate AVN-MIN in human airway organoids, quantify intracellular nucleotide pools and infectious-virus production, and determine pharmacological interactions using concentration-response matrices. Subsequent animal studies should establish drug exposure, tolerability, and therapeutic benefit relative to MIN alone.

## Conclusion

AVN-MIN reduced hMPV-GFP expression in RPE cells and retinal organoids and produced the largest decrease in normalized viral RNA features in RPE cells among the tested treatments. Its activity was accompanied by infection- and host transcriptional and metabolic responses. These findings support further evaluation of AVN-MIN, including infectious-virus measurements and dose-response studies in preclinical and clinical settings.

## Acknowledgements

The facilities and expertise of the Helsinki Metabolomics Center, supported by the Faculty of Medicine of the University of Helsinki, HiLIFE and Biocenter Finland, are gratefully acknowledged.

## Funding

This work was supported by NTNU Health and Life Science Seed Funding 2026 (project “Antiviral folding”). Open-access funding is provided by the Norwegian University of Science and Technology (NTNU), including St. Olavs Hospital - Trondheim University Hospital.

CRediT authorship contribution statement Investigation: Erlend Ravlo, Rakel Rian Sæther, Aleksandr Ianevski, Jørn-Ove Schjølberg, Hilde Lysvand, Juho T. Väänänen, Toveann Ahlnäs and Denis Kainov. Supervision: Anni I. Nieminen, Anne M. Mäkelä, Magnar Bjørås, Denis E. Kainov. Writing - review and editing: All authors. All authors reviewed, revised and approved the final manuscript.

## Data availability

Data supporting the findings are presented in the manuscript and Supplementary Materials, including microscopy images, exploratory compound-response data, cytokine-array images, and processed transcriptomic and metabolomic analyses. Raw RNA sequencing data are available in the NCBI Gene Expression Omnibus (GEO) under accession numbers GSE356173 and GSE356172.

## Ethics approval and consent to participate

Not applicable.

## Declaration of generative AI and AI-assisted technologies in the manuscript preparation process

ChatGPT (OpenAI) was used to assist with language and figure editing. The authors are responsible for verifying the analyses, figures and text and for the scientific interpretation and final published article.

