## Supplementary material for "AVN-944 combined with mindeudesivir attenuates human metapneumovirus infection in vitro": supp

Supplementary figures

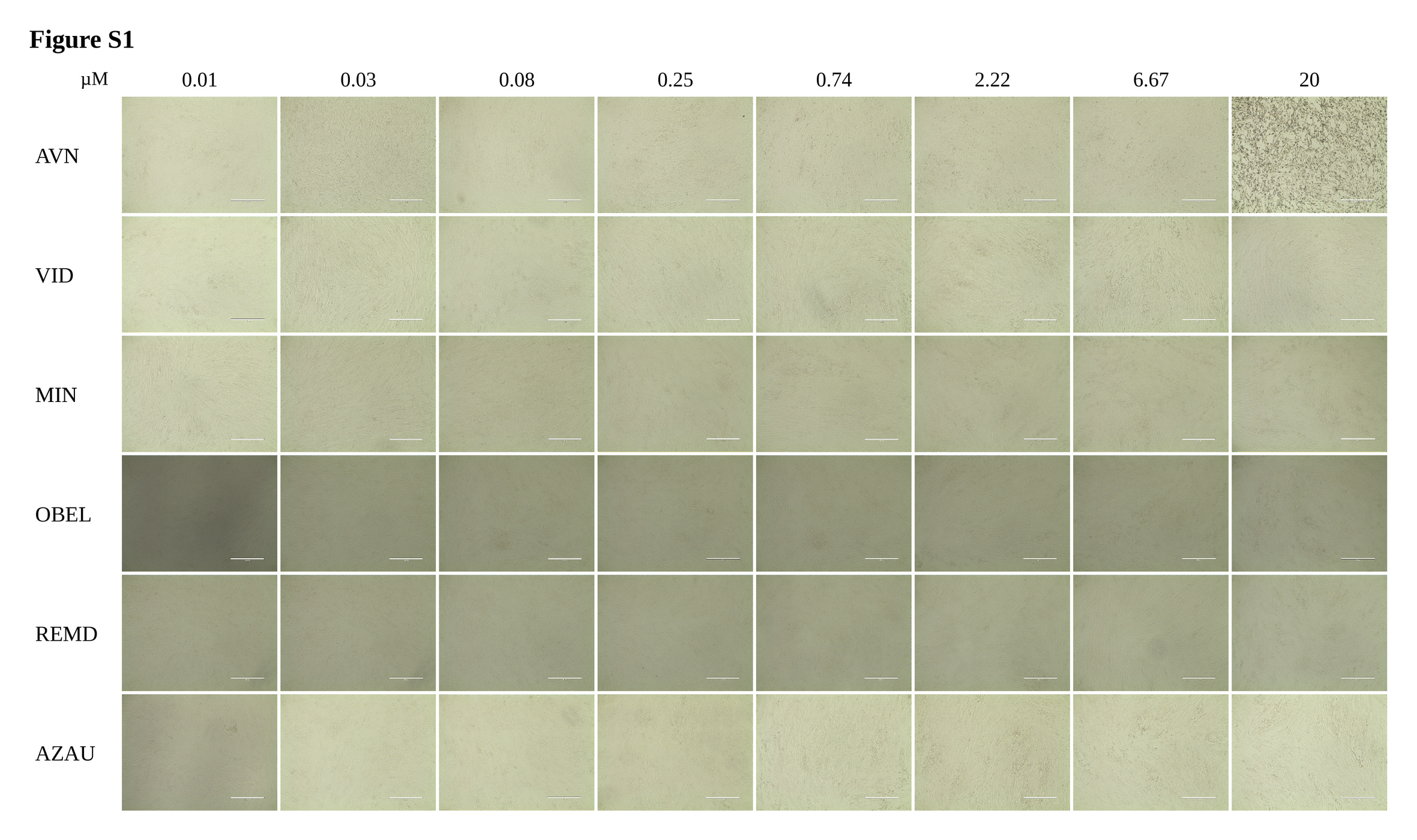

Figure S1. Bright-field microscopy from the single-agent hMPV-GFP screen. Images show AVN, VID, MIN, OBEL, REMD and AZAU (top to bottom) at eight increasing concentrations (0.01–20 µM, left to right), matching Figure 1B.

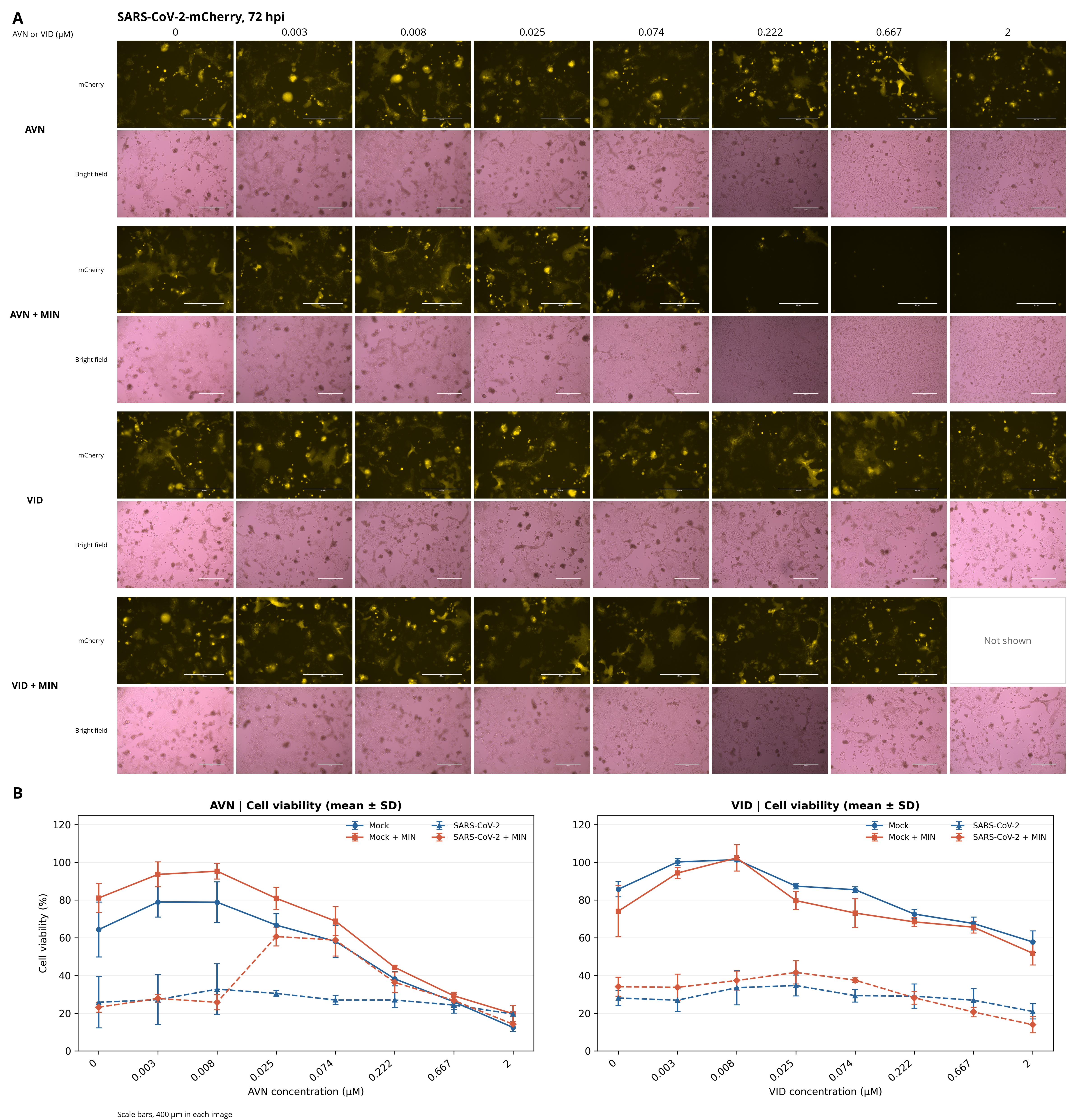

Figure S2. SARS-CoV-2-mCherry microscopy and cell viability following AVN, VID and MIN treatment in A549-ACE2 cells at 72 hpi. (A) Representative fluorescence and bright-field images grouped by AVN, AVN+MIN, VID and VID+MIN treatment (top to bottom), with two rows per treatment. Columns show AVN or VID concentrations of 0, 0.003, 0.008, 0.025, 0.074, 0.222, 0.667 and 2 µM; MIN was fixed at 1 µM in the AVN+MIN and VID+MIN rows. Each image retains its original 400 µm scale bar; fields of view differ between modalities. The VID+MIN fluorescence image assigned to 0.667 µM is retained; the 2 µM fluorescence panel is not shown because its source file duplicated that image. (B) Cell viability in mock- and SARS-CoV-2-exposed cells for AVN-containing conditions (left) and VID-containing conditions (right), expressed as mean ± SD. Solid lines indicate mock exposure and dashed lines indicate SARS-CoV-2 exposure. Viability measurements do not directly quantify antiviral activity.

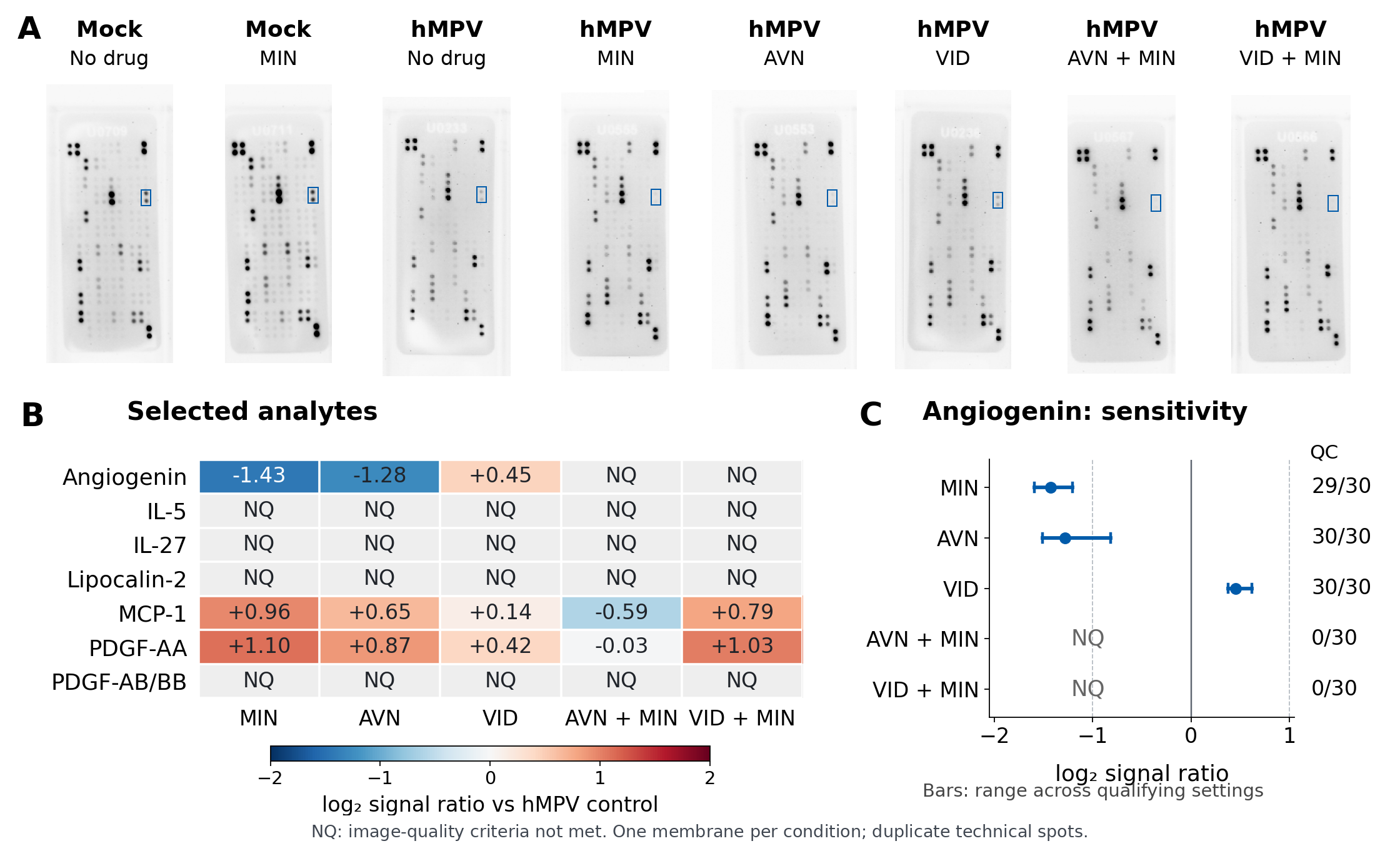

Figure S3. Human XL Cytokine Array images and exploratory densitometry. (A) Eight ARY022B membranes in the corrected order: untreated mock, MIN-treated mock, untreated hMPV, and hMPV treated with MIN, AVN, VID, AVN+MIN or VID+MIN. Blue boxes identify angiogenin (A7/A8). (B) Background-corrected log₂ image-signal ratios for seven analytes retained from the earlier figure, relative to untreated hMPV; reference normalization was not applied. NQ indicates failure of image-quality criteria in the treatment or control. (C) Angiogenin log₂ image-signal ratios and ranges across qualifying analysis settings; counts give qualifying settings out of 30. Ranges reflect processing sensitivity, not confidence intervals. Each condition has one membrane and duplicate technical spots. Measurements describe the processed 8-bit images. Complete results for 105 analytes and seven comparisons are provided in Supplementary Data 1.

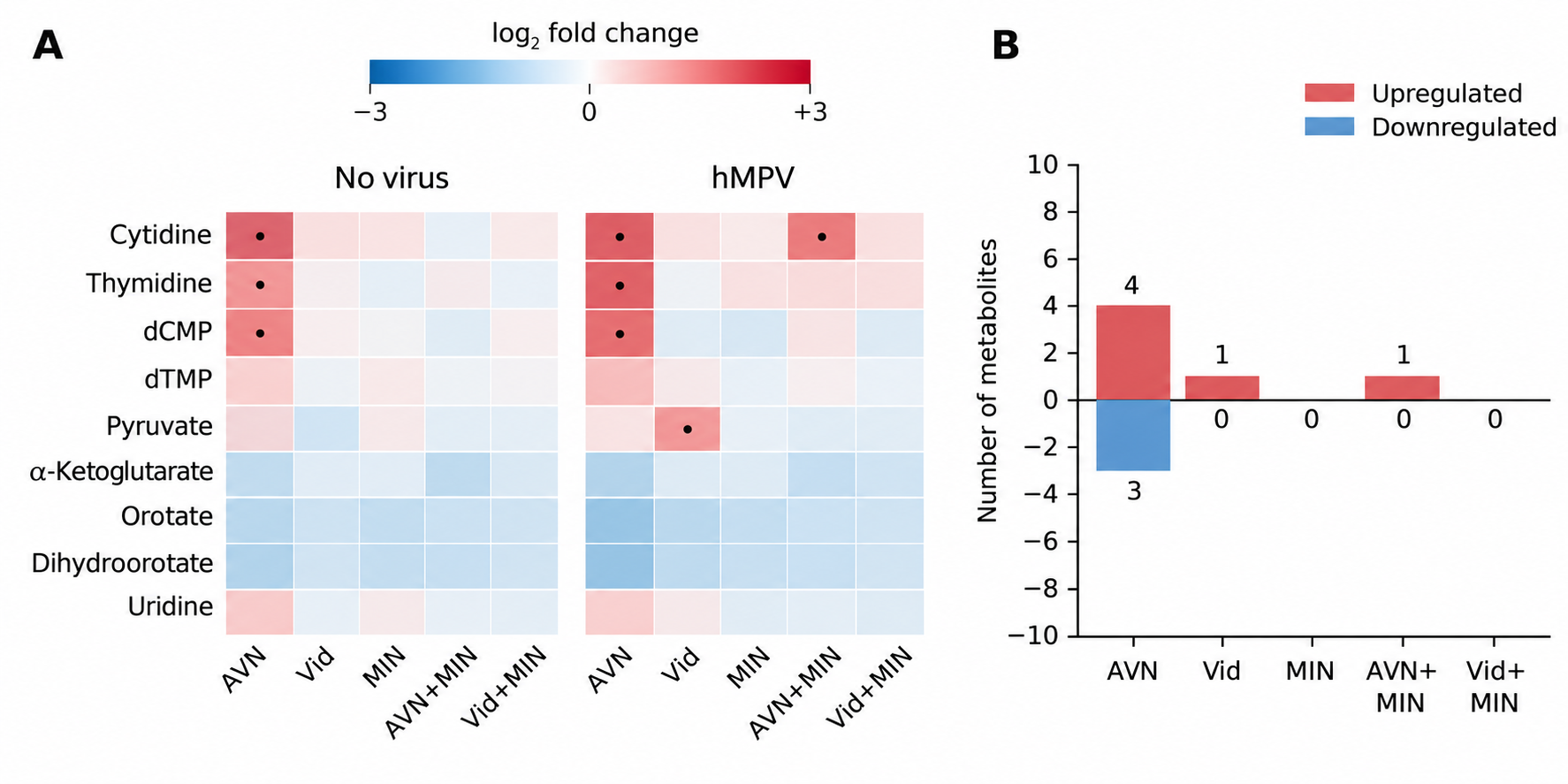

Figure S4. Metabolic responses to nucleotide-targeting treatments in human retinal organoids. (A) Heatmap of selected metabolites following AVN, VID, MIN, AVN–MIN and VID–MIN treatment, relative to infection-matched untreated controls. Metabolites with FDR-significant changes in at least one comparison and additional prespecified nucleotide- or central-carbon-related metabolites are shown; dots indicate BH FDR < 0.05. (B) Numbers of increased and decreased metabolites (BH FDR < 0.05, |log₂FC| ≥ 1). Three biological replicates per condition; metabolites with missing measurements were excluded.
